# Effects of Hydrogel Properties on Human iPSC-Derived Macrophage Phenotype

**DOI:** 10.64898/2026.12.28.774883

**Authors:** Samuel Sung, Carina Zirkler, Felicity Eggers, Edwin Emilio Valdivia Malqui, Nico Lachmann, Kara Spiller

**Author notes:** These authors contributed equally to this work (Samuel Sung, Carina Zirkler).

## Abstract

Macrophage cell therapies leverage the diverse roles of macrophages in regulating inflammation and tissue repair but remain limited by poor cell retention, phenotypic instability, and challenges associated with primary cell sourcing. Biomaterials offer the potential to address issues with cell retention and phenotype instability, while induced pluripotent stem cell-derived macrophages (iPSC-Ms) offer a scalable and engineerable alternative to conventional peripheral blood monocyte-derived macrophages (MDMs). However, the interactions between iPSC-Ms and biomaterial delivery systems remain poorly understood. Here, we investigated how cell source and gelatin methacryloyl (GelMA) hydrogel formulation influence macrophage viability and phenotype, and whether encapsulated iPSC-Ms, in turn, can influence the phenotype of surrounding macrophages through secreted factors. Human MDMs and iPSC-Ms derived from two independent iPSC lines were encapsulated within GelMA hydrogels varying in polymer concentration, degree of methacryloyl modification, and photoinitiator concentration. Macrophage viability, survival, and expression of CD64, CD86, CD163, and CD206 were strongly influenced by biomaterial properties and cell source. Secreted factors from GelMA-encapsulated iPSC-Ms influenced the phenotype of surrounding MDMs. These findings demonstrate that iPSC-M-biomaterial interactions are both cell-source- and formulation-dependent and highlight the importance of considering iPSC line, biomaterial properties, and interactions with surrounding immune cells when designing biomaterial-assisted iPSC-M therapies.

## Introduction

Macrophage cell therapy is an emerging therapeutic strategy that leverages the central roles of macrophages in coordinating immune and stromal responses during inflammation, tissue repair, and disease, with growing applications in regenerative medicine, inflammatory disease, and cancer. However, the same phenotypic plasticity that allows macrophages to coordinate such diverse processes also presents challenges for therapeutic translation, as polarized macrophages fail to sustain a desired phenotype following administration to the recipient microenvironment (reviewed in Ref [1, 2]). Direct administration presents an additional challenge because injected cells are rapidly cleared from the treatment site and may redistribute to off-target organs, including the lungs, spleen, and liver, reducing the number of therapeutic cells that persist where they are needed [3, 4]. Biomaterial-assisted cell delivery provides a potential strategy to address both limitations by locally retaining macrophages while simultaneously providing signals that regulate their phenotype [5, 6].

Biomaterials used for cell delivery can serve distinct functions depending on the intended therapeutic mechanism. Stable matrices can retain therapeutic cells within the material, physically separating them from surrounding host cells while permitting paracrine signaling, whereas degradable or permissive matrices can provide transient protection during delivery before allowing therapeutic cells to egress and directly interact with the surrounding tissue. This distinction may be particularly relevant for macrophage therapies, as macrophages exert regenerative functions through both secreted factors and direct cellular interactions, including clearance of cell and tissue debris and physical stabilization of developing vasculature. Beyond the challenges associated with delivery, the source and manufacturing of therapeutic macrophages remain major barriers to clinical translation.

Conventional macrophage therapies rely primarily on monocytes isolated from peripheral blood from patients or healthy donors and differentiated into monocyte-derived macrophages (MDMs), which introduce donor-to-donor variability, the potential for defective immune cell behavior, and limitations in the number of cells available for treatment. Induced pluripotent stem cells (iPSC’s) provide the opportunity to overcome current limitations in donor-to-donor variability and cell sourcing while enabling upstream, ex vivo engineering via scalable and standardized production of macrophages (reviewed in Ref [7]). However, the response of iPSC-Ms to biomaterials, and whether they diverge from that of MDMs, remains poorly understood.

Advances in differentiation and bioreactor technologies have enabled reproducible generation of iPSC-Ms, creating opportunities for both disease modeling and off-the-shelf cell therapies [8–10]. iPSC-Ms express canonical macrophage markers, perform characteristic functions including phagocytosis and cytokine secretion, and respond to conventional inflammatory and reparative stimuli [11–13]. Nevertheless, iPSC-Ms are not necessarily interchangeable with adult blood-derived macrophages. Previous comparisons have demonstrated broad similarities between iPSC-Ms and MDMs while also identifying source-dependent differences in transcriptional profiles, surface-marker expression, inflammatory signaling, and responses to environmental stimuli [14–16]. Moreover, emerging evidence indicates that the originating iPSC line can influence the functional and transcriptional phenotype of iPSC-Ms even under standardized differentiation conditions [17]. Thus, although iPSC technology may reduce limitations associated with primary-cell sourcing and donor-to-donor variability, the developmental origin and source of iPSC-Ms may also introduce distinct biological differences that require consideration before their therapeutic use. Biomaterials can exert dramatic control over macrophage phenotype, which can facilitate macrophage cell therapy in a more manufacturing-friendly way than other macrophage engineering strategies. Biomaterials can alter macrophage phenotype through properties including stiffness, architecture, degradability, and ligand presentation, providing an opportunity to simultaneously retain therapeutic cells and regulate their behavior following transplantation (Reviewed in Refs[18, 19], [20]). However, while the response of MDMs to biomaterials has been extensively studied, this is not the case for iPSC-Ms.

This study was designed to answer important unresolved questions regarding interactions between iPSC-M’s and biomaterials, including whether biomaterial properties differentially influence iPSC-M behavior compared to MDMs, and whether the iPSC cell line matters. Gelatin methacryloyl (GelMA) hydrogels were selected for this purpose because they are biocompatible, cell-adhesive, and readily tunable through changes in polymer and crosslinking parameters. Our previous work further demonstrated that GelMA encapsulation can promote a temporal proinflammatory-to-reparative transition in primary murine macrophages, which is desirable for regenerative medicine applications, suggesting that the material itself can function as an immunomodulatory cell-delivery platform [21]. We hypothesized that macrophage-biomaterial interactions depend on both cell source and biomaterial properties, and therefore biomaterial delivery systems optimized for primary MDMs may not elicit equivalent responses in iPSC-derived macrophages or across different iPSC lines. To test this hypothesis, we fabricated GelMA hydrogels of two formulations: more crosslinked hydrogels that would enable cell containment, and less crosslinked hydrogels that would enable cell deposition and release (**Fig. 1A**). Human MDMs or iPSC-M’s derived from two independent iPSC sources (NIH and Selene) were encapsulated within the GelMA hydrogels. We evaluated cell survival following encapsulation, characterized temporal changes in macrophage phenotype marker expression, and investigated whether GelMA-encapsulated iPSC-M’s could influence surrounding human macrophages through paracrine signaling. Together, these studies establish how macrophage source, iPSC line, and biomaterial formulation interact to regulate macrophage responses and identify considerations for translating biomaterial strategies developed with primary macrophages to iPSC-derived macrophage therapies.

**Fig 1.**
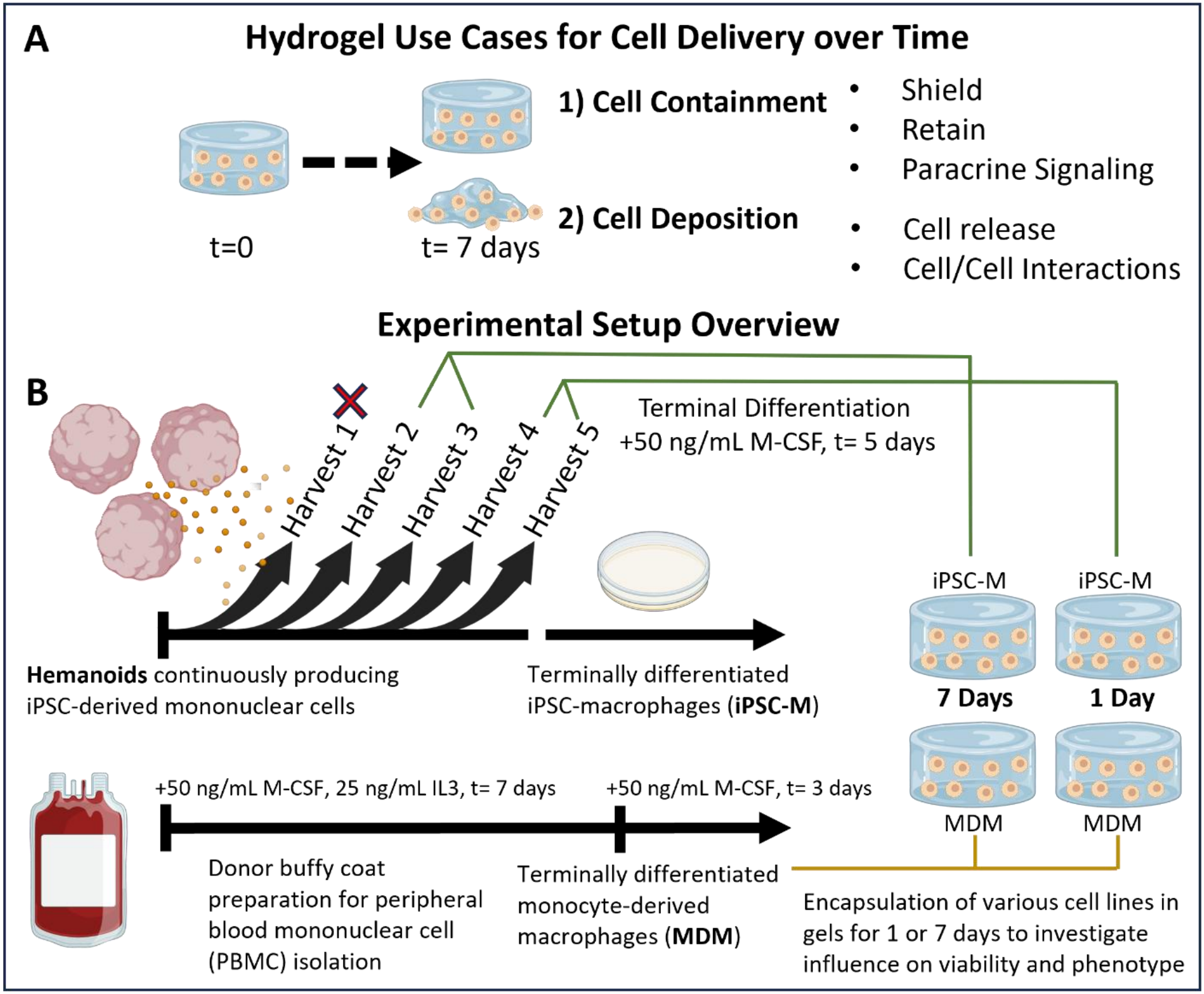
Experimental overview of hydrogel-mediated macrophage delivery and comparison of human iPSC-derived and monocyte-derived macrophages. **A)** Schematic illustrating two hydrogel cell-delivery strategies based on more crosslinked hydrogels for cell containment or less crosslinked hydrogels for cell release. **B)** Parallel generation and evaluation of iPSC-derived macrophages (iPSC-M’s) generated from two independent iPSC lines (NIH and Selene), and monocyte-derived macrophages (MDMs).

## Materials and Methods

### Experimental Design

We evaluated hydrogels with biophysical properties designed to enable two different use-cases for macrophage delivery: 1) Cell Containment, using a more crosslinked hydrogel designed to retain macrophages and shield them physically from surrounding cells, and 2) Cell Deposition, using a less crosslinked hydrogel designed to protect cells during delivery but then release them into the surrounding environment so that they can physically interact with surrounding cells (**Fig. 1A**). For iPSC-M’s, we utilized hematopoietic organoids (hemanoids) which were generated according to previously established differentiation protocols [8, 17, 22] and maintained for five sequential harvests, producing suspension myeloid cells that were subsequently terminally differentiated into mature iPSC-M’s in recombinant human macrophage colony-stimulating factor (M-CSF)-containing media prior to GelMA encapsulation (**Fig. 1B**). To accommodate the sequential nature of iPSC-M production, cells from earlier harvests (harvests 2–3) were used for 7-day encapsulation experiments, whereas cells from later harvests (harvests 4–5) were used for 1-day encapsulation experiments. Experiments were temporally offset such that the 1- and 7-day groups could be collected within a similar experimental time point window while accommodating differences inherent to sequential iPSC-M production.

In parallel, MDMs were derived from monocytes isolated from peripheral blood buffy coats according to our previously described methods [15]. MDMs collected at day 7 of differentiation were encapsulated in hydrogels for 7 days, and MDMs collected at day 13 of differentiation were encapsulated in hydrogels for 1 day, for collection at the same time point and same total duration in culture. Macrophage viability and phenotype were measured using trypan exclusion and/or flow cytometry. Finally, conditioned media from hydrogels containing iPSC-M’s was used to investigate the effects of secreted factors on MDMs, for a preliminary investigation into whether delivered iPSC-M’s could influence the behavior of other macrophages they would encounter at a site of implantation, since this is an important function of macrophage cell therapies.

### Production of iPSC Organoids and Macrophages

For this study, two healthy donor-derived iPSC lines were used: LiPSC-GR1.1 (RUCDRi002-A; <u>NIH</u>), derived from a male donor, and hCD34iPSC11 (MHHi015-B; <u>Selene</u>), generated from peripheral blood CD34+ cells from a female donor. Both lines were maintained under feeder-free conditions and differentiated using the same protocol. Paasch et al. previously demonstrated comparable production efficiency and macrophage differentiation of these same NIH and Selene lines using the feeder-free production platform [15, 23]. Briefly, undifferentiated iPSCs were expanded on Geltrex-coated culture vessels before initiation of mesodermal differentiation. On day 0, iPSCs were transferred to non-tissue culture 6-well plates and cultured in suspension in *Mesoderm priming 1a* medium **(Supp. Table 1)** on an orbital shaker at 70 rpm, 37°C, and 5% CO_2_. After 24 hours (Day 1), the media was replaced with *Mesoderm Priming 1b* media, and cells were maintained under the same culture conditions. On day 4, when aggregates become increasingly more visible as cystic and translucent (∼100-300 µm), the media was replaced with *Mesoderm priming II* and the orbital shaker speed was increased to 85 rpm.

Mesoderm Priming II medium was refreshed on day 7. On day 10, the resulting hemanoids were transferred to X-VIVO 15-based *differentiation* medium supplemented with 25 ng/mL of recombinant human IL-3 and 50 ng/mL of recombinant human M-CSF to promote myeloid differentiation and continuous production of iPSC-derived macrophages.

Harvested cells were separated, filtered, collected, and cultured for terminal differentiation in non-tissue culture treated plates with differentiation medium II comprising RPMI 1640 supplemented with 10% heat-inactivated fetal bovine serum, 1% penicillin/streptomycin, and 50 ng/mL M-CSF for 7 days prior to use in experiments as iPSC-M’s **(Supp. Fig. 1)**.

### Characterization of iPSC-M’s Across Harvests

Upon collection of each harvest, mononuclear cells were split so that an aliquot of the sample could be stained and analyzed for flow cytometry markers (CD45, CD11b, CD14, CD163, CD66b and Live/Dead). The remainder of the harvest was transferred into non-tissue culture treated polystyrene, 35-mm dishes and terminally differentiated in RPMI 1640 supplemented with 10% heat-inactivated fetal bovine serum, 1% penicillin/streptomycin, and 50 ng/mL M-CSF and maintained in culture until ready for experimentation. To assess myeloid cell morphology following iPSC differentiation, approximately 20,000-30,000 cells were cytocentrifuged onto glass slides at 700 rpm for 10 min and allowed to air dry. Cells were subsequently stained with 0.25% May-Grünwald solution for 5 min followed by 5% Giemsa solution for 20 min, washed, air dried, and imaged using light microscopy. Morphology, in conjunction with flow-cytometric expression of the listed markers, was used to support the successful production of monocytes/macrophages from iPSCs.

Flow cytometry was conducted as a quality control on all harvests to confirm mononuclear production. Sample harvests were aspirated and resuspended in 50 µL MACS buffer (PBS supplemented with 0.5% BSA and 2 mM EDTA) containing 1 µL Human TruStain FcX™ Fc receptor blocking reagent (Miltenyi, 130-059-901) per sample. Samples were incubated for 10 min at 4 °C, followed by the addition of 150 µL staining solution containing fluorophore-conjugated antibodies against CD45 (eFluor 450; 1 µL/sample; Invitrogen, 48-0459-42), CD11b (PE-Cy7; 1 µL/sample; Invitrogen, 24-0118-42), CD14 (PE; 1 µL/sample; Invitrogen, 12-0149-42), CD66b (FITC; 1 µL/sample; BioLegend, 305104), and CD163 (APC; 1 µL/sample eBioscience, 17-1639-42). Samples were incubated for 20 min at 4 °C protected from light, centrifuged to remove unbound staining reagents, and resuspended in 100 µL MACS buffer. Samples were acquired using a CytoFLEX S flow cytometer for 100,000 events (Beckman Coulter, Brea, CA, USA) and analyzed using FlowJo v10 (BD Biosciences, Franklin Lakes, NJ, USA).

### Peripheral Blood Monocyte-Derived Macrophage Differentiation

Human donor buffy coat blood was obtained from anonymous healthy donors through the German Red Cross (Deutsches Rotes Kreuz; DRK). The use of human donor blood and blood-derived cells was approved by the Ethics Committee of Hannover Medical School (Medizinische Hochschule Hannover; MHH; approval no. 1427-2012). All donors provided informed consent for the scientific use of donated blood products in accordance with DRK requirements and institutional ethical guidelines. Peripheral blood mononuclear cells (PBMCs) were isolated from buffy coat blood by density-gradient centrifugation using Biocoll Separating Solution (460 × *g*, 46 min), consistent with previously established methods [15]. Monocytes isolated from the PBMC fraction were cultured in complete RPMI 1640 supplemented with 50 ng/mL M-CSF and 25 ng/mL recombinant human interleukin-3 (IL-3) to promote differentiation into monocyte-derived macrophages (MDMs). On day 3, cultures were supplemented with 50% fresh differentiation medium. On day 7, the media was completely replaced with RPMI 1640 supplemented with 50 ng/mL M-CSF. Cells were maintained for an additional 3 days and used for subsequent experiments on day 10. In select experiments, macrophages were polarized for 24 h with 100 ng/mL LPS and 20 ng/mL IFN-γ or 20 ng/mL IL-4 to provide pro-inflammatory and reparative reference phenotypes, respectively. The same polarization conditions were applied to MDMs, NIH iPSC-M’s, and Selene iPSC-M’s. Macrophages were encapsulated in GelMA (1 × 10^6^ cells/construct) without prior polarization.

### GelMA Synthesis, Characterization, and Macrophage Encapsulation

Gelatin methacryloyl (GelMA) was synthesized from type A porcine skin gelatin (300 Bloom; Sigma-Aldrich, G1890) by dissolution in 0.1 M carbonate buffer (pH 9.0) and reaction with methacrylic anhydride at 37 °C for 24 h. Modified GelMA was dialyzed against distilled water using 12–14 kDa molecular-weight-cutoff membranes at 40 °C for 7 days with daily water changes, followed by freezing and lyophilization for 1 week. GelMA modification was characterized by ^1^H-NMR spectroscopy at the Drexel University NMR Center using a 500-MHz Varian NMR spectrometer. Samples were prepared at 3 mg/mL in D₂O (Sigma-Aldrich, 151882), and spectra were processed using Bruker TopSpin software. Degree of modification was quantified using the Habeeb method [24] as modified by Lee and Shirahama [25], with medium- and high-modification GelMA corresponding to approximately 80% and 90% modification, respectively.

GelMA photocrosslinking was characterized by oscillatory time-sweep rheology using a TA Instruments Discovery rheometer equipped with a UV-compatible 1° cone-and-plate geometry. Storage (G′) and loss (G″) moduli were continuously measured at an angular frequency of 1 Hz and an oscillatory strain of approximately 1.15%. Following a 60s baseline period, samples were irradiated with 365-nm light at 35 mW/cm² for 60 s while oscillatory measurements continued. UV exposure was discontinued at 120 s, matching the photocrosslinking conditions used for cell encapsulation. Changes in G′ during irradiation were used to characterize photocrosslinking kinetics, and G′ at the completion of UV exposure was used to characterize the resulting hydrogel modulus.

For formulation screening, medium- and high-modification GelMA was prepared at 3% or 5% (w/v) in complete macrophage culture medium containing M-CSF and combined with lithium phenyl-2,4,6-trimethylbenzoylphosphinate (LAP) at either 0.05% or 0.5% (w/v), generating eight formulations varying in degree of modification, GelMA concentration, and LAP concentration. Terminally differentiated macrophages (1 × 10^6^ cells/construct) were resuspended in 40 µL of GelMA precursor solution and photocrosslinked with 365-nm light at 35 mW/cm² for 1 min before addition of complete culture medium.

### Detachment and Digestion Protocol for Macrophage Retrieval

All GelMA-encapsulated samples were lightly detached from the bottom surface of the well plate using a pipette tip. Next, all samples and controls were treated with 200 µL of 3 mg/mL type II collagenase resuspended in 1X PBS at 37°C for 20 minutes. Cell digests were collected and centrifuged at 500 x g for 5 min to form a pellet. Concurrently, all sample wells were treated with 200 µL of warmed 0.1 mM trypsin/EDTA in RPMI 1640 and incubated for 40 minutes to detach any macrophages adhered to the bottom of the plate, which was important since a major goal was to compare the effects of hydrogels designed to retain cells vs. allow them to egress into the surrounding environment. Both the digested and detached cells for each sample were combined and centrifuged again to create a homogeneous pellet for each sample.

### Flow Cytometry Staining and Analysis

All samples undergoing phenotypic analysis were resuspended in 50 µL MACS buffer (PBS supplemented with 0.5% BSA and 2 mM EDTA) containing 1 µL Fc receptor blocking reagent per sample and incubated for 10 min at 4 °C. Samples were subsequently stained in a final volume of 200 µL with fluorophore-conjugated antibodies against CD45 (eFluor 450; 1 µL/sample; Invitrogen, 48-0459-42), CD64 (FITC; 0.5 µL/sample; Invitrogen, 11-0649-42), CD86 (PE; 0.25 µL/sample; Invitrogen, 12-0869-42), CD163 (APC; 1 µL/sample; eBioscience, 17-1639-42), and CD206 (PE-Cy7; 0.67 µL/sample; BioLegend, 321124). Samples were incubated for 20 min at 4 °C protected from light, washed by centrifugation to remove unbound antibody, and resuspended in 100 µL MACS buffer for acquisition.

An unstained control and fluorescence-minus-one (FMO) controls were prepared for each fluorophore/marker included in the panel and processed in parallel with experimental samples. The unstained control was used to establish background autofluorescence, while individual FMO controls were used to establish marker-positive gating boundaries while accounting for fluorescence spillover and spread from the remaining fluorophores in the panel. Samples were acquired using a CytoFLEX S flow cytometer (Beckman Coulter, Brea, CA, USA) and analyzed using FlowJo v10 (BD Biosciences, Franklin Lakes, NJ, USA). Cells were sequentially gated to identify the population of interest, followed by analysis of CD64, CD86, CD163, and CD206 expression. Representative FMO controls and the complete gating hierarchy are provided in **Supp. Fig. 2**.

### Statistical analysis

GraphPad Prism v11 (GraphPad Software, Boston, MA, USA) was used for all statistical analyses and data visualization. Data are presented as mean ± standard deviation (SD), unless otherwise indicated. Outliers were identified and removed using the ROUT method, and data distributions were assessed for normality prior to statistical analysis. Depending on the experimental design, statistical comparisons were performed using one-way analysis of variance (ANOVA), two-way ANOVA followed by Tukey’s multiple comparisons test, or two-tailed t-tests. The specific statistical test and number of biological and technical replicates used for each experiment are indicated in the corresponding figure legends. Statistical significance was defined as p < 0.05, with significance denoted as *p < 0.05, **p < 0.01, ***p < 0.001, and ****p < 0.0001.

## Results

### iPSC cell line influences macrophage phenotype marker profile

Macrophages released into suspension from iPSC-derived organoids were collected across sequential harvests and characterized by morphology and flow cytometry prior to terminal differentiation. Giemsa-stained cytospin preparations demonstrated a predominantly mononuclear morphology across harvests (**Fig. 2A**). Flow cytometric analysis showed increasing expression of myeloid-associated surface markers over sequential harvests (**Fig. 2B**). Expression of the hematopoietic marker CD45 increased from approximately 30% during the first harvest to approximately 65% during later harvests (**Supp. Fig. 3**). Expression of myeloid markers CD11b, CD14, and CD163 similarly increased across later harvests, while CD66b (a marker of granulocytes) expression remained comparatively low.

**Fig 2.**
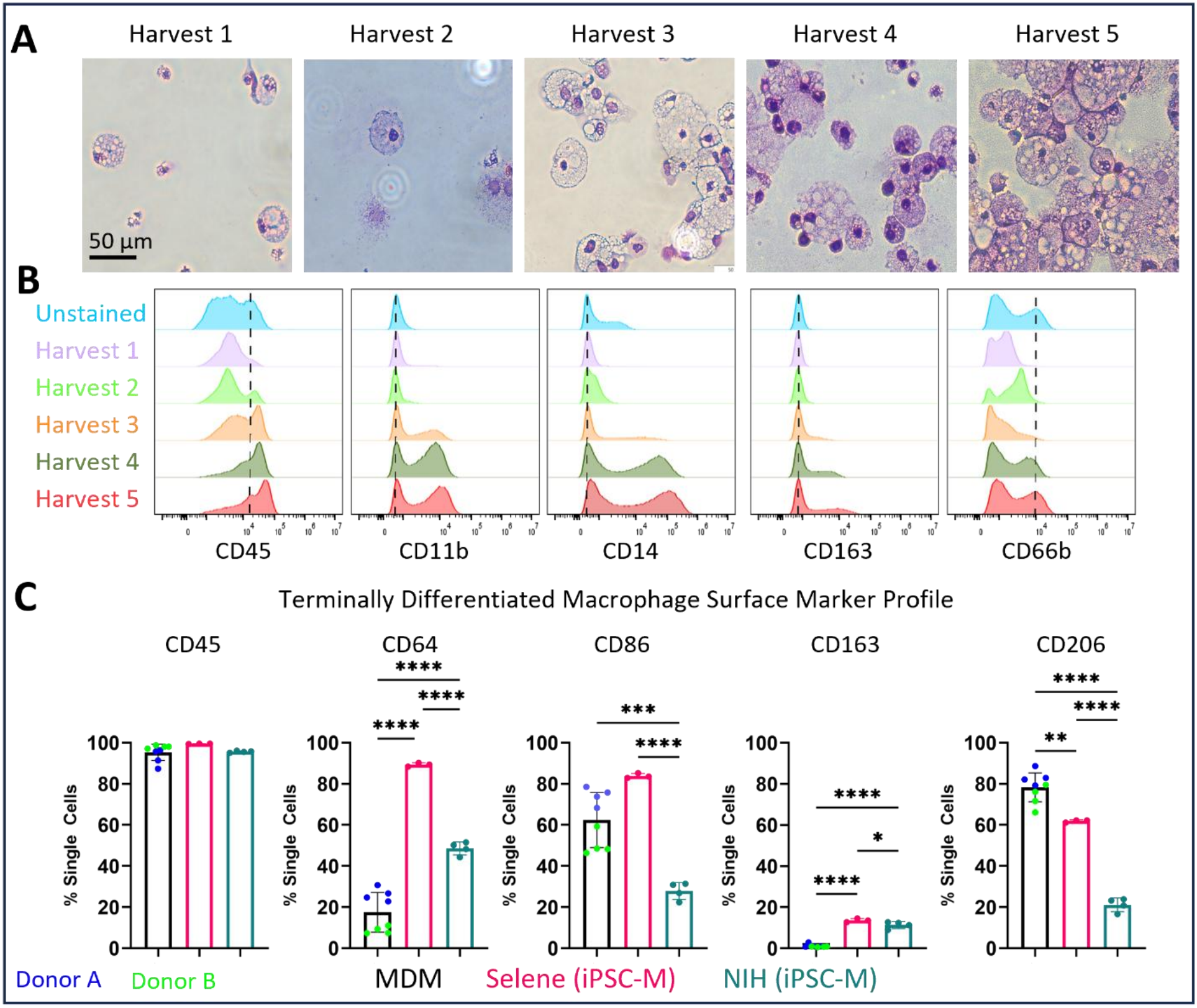
Characterization of mononuclear myeloid cell production from Hemanoids and macrophage phenotype following terminal differentiation. **A)** Representative Giemsa-stained cytospin preparations of cells collected across sequential organoid harvests. **B)** Representative flow cytometry histograms of cells collected across sequential harvests showing expression of the pan-leukocyte marker CD45, myeloid marker CD11b, monocyte/macrophage-associated markers CD14 and CD163, and granulocyte-associated marker CD66b. **C)** Phenotype marker profiles of primary monocyte-derived macrophages (MDMs) and terminally differentiated Selene and NIH iPSC-derived macrophages (iPSC-M’s), including CD45 and two markers associated with pro-inflammatory phenotypes (CD64, CD86), and two markers associated with reparative phenotypes (CD163, CD206). Statistical significance was determined by one-way ANOVA followed by Tukey’s multiple comparisons test. n = 4. Bars represent mean ± SD. *p < 0.05, **p < 0.01, ***p < 0.001, ****p < 0.0001.

Following collection, iPSC-derived macrophages underwent terminal M-CSF differentiation to allow complete maturation of iPSC-M’s. Terminally differentiated Selene and NIH iPSC-M’s exhibited distinct surface-marker profiles compared with each other and with MDMs (**Fig. 2C**). Expression of CD45 was high across all three macrophage sources, with approximately 90% positivity in MDMs and both iPSC-M populations, although greater donor-to-donor variability was observed among MDMs. Expression of macrophage phenotype markers was markedly different across the cell sources. Expression of the Fcγ receptor and pro-inflammatory marker CD64 was 90% in Selene iPSC-M’s compared to only 50% in NIH iPSC-M’s and 20% in MDMs. Expression of the antigen receptor and pro-inflammatory marker CD86 was also much higher in Selene iPSC-M’s compared to NIH iPSC-M’s and MDMs. Expression of the scavenger receptor and reparative phenotype marker CD163 was low across all groups, with less than 1% positivity in MDMs and approximately 18% in both iPSC-M lines. Expression of the mannose receptor and reparative phenotype marker CD206 was highest in MDMs, followed by Selene iPSC-M’s and then NIH iPSC-M’s. Across all markers, expression was very uniform in iPSC-M’s and more variable in MDMs. Together, these results demonstrate sustained production of mononuclear myeloid cells from iPSC-derived organoids, with distinct surface-marker profiles compared to MDMs and depending on the iPSC line.

### MDMs and iPSC-M’s exhibit similar responses to polarizing stimuli

MDMs and NIH iPSC-M’s were stimulated to pro-inflammatory or reparative phenotypes with LPS/IFNγ or IL-4, respectively, and analyzed by flow cytometry for a panel of markers associated with pro-inflammatory (CD64, CD86) or reparative (CD163, CD206) phenotypes. Uniform Manifold Approximation and Projection (UMAP) analysis of terminally differentiated macrophages demonstrated broad overlap between the two MDM donors, while NIH iPSC-M’s exhibited a more densely localized distribution within the overall macrophage population (**Fig. 3A**). Following polarization, UMAP analysis showed substantial overlap between LPS/IFNγ- and IL-4-treated MDMs, whereas LPS/IFNy- and IL-4-treated iPSC-M’s were more distinctly separated (**Fig. 3B**).

**Fig 3.**
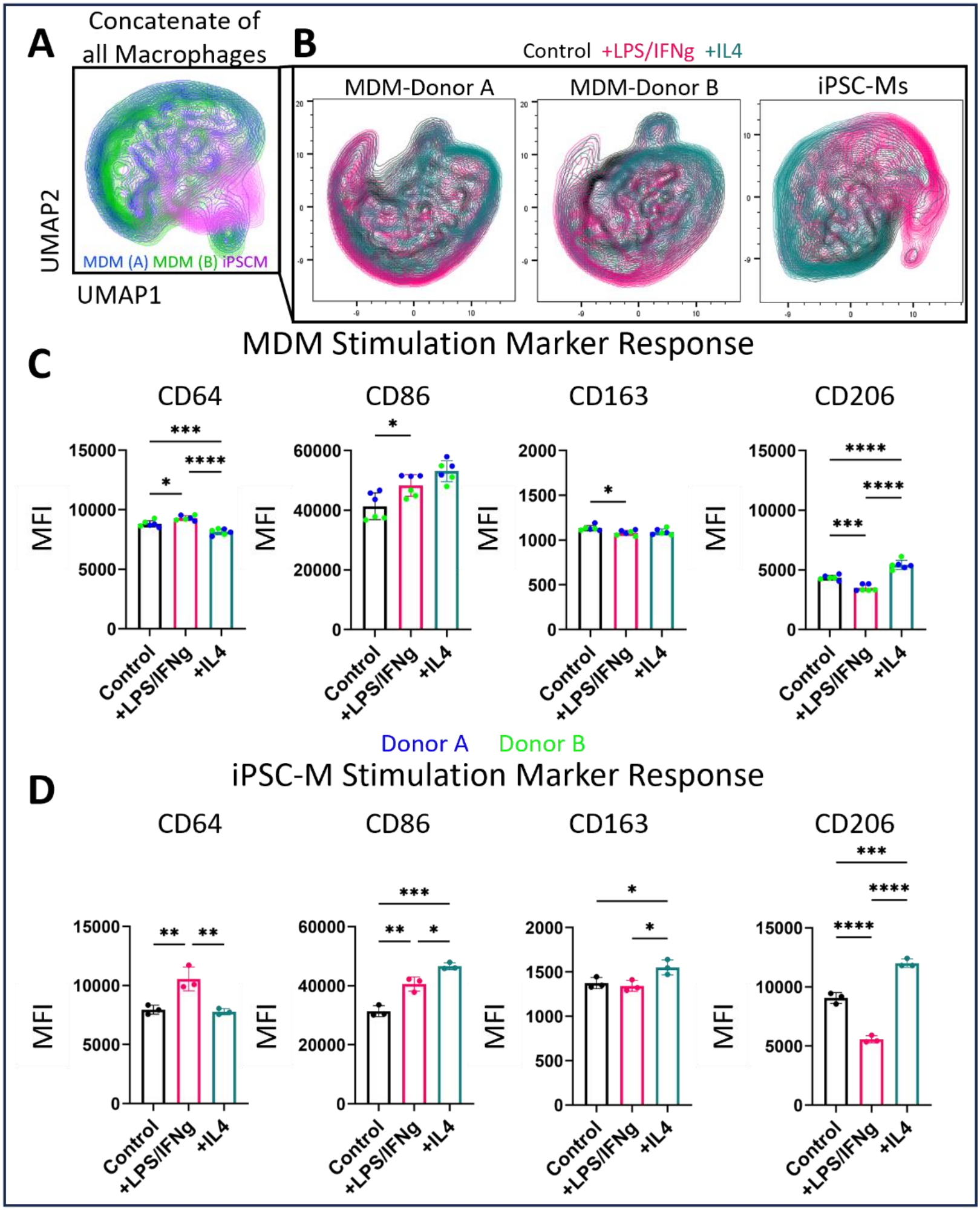
MDMs and iPSC-M’s exhibit distinct phenotypic responses to macrophage-polarizing stimuli. MDMs and NIH iPSC-M’s were stimulated for 24 h with LPS/IFNγ or IL-4 or were maintained as unstimulated controls prior to flow cytometric analysis. **A)** UMAP visualization of multidimensional surface-marker expression. **B)** Individual UMAPs show the distributions of unstimulated, LPS/IFNγ-stimulated, and IL-4-stimulated populations for each MDM donor and iPSC-M’s. **C)** Mean fluorescence intensity (MFI) of CD64, CD86, CD163, and CD206 in MDMs following stimulation (n = 2 donors, n = 3 replicates/donor). **D)** MFI of CD64, CD86, CD163, and CD206 in NIH iPSC-M’s following stimulation (n = 3). Statistical significance was determined by one-way ANOVA followed by Tukey’s multiple comparisons test. Bars represent mean ± SD. *p < 0.05, **p < 0.01, ***p < 0.001, ****p < 0.0001.

In MDMs, LPS/IFNγ stimulation significantly increased CD64 and CD86 expression and decreased CD163 expression relative to unstimulated controls (**Fig. 3C**). IL-4 stimulation significantly increased CD86 and CD206 expression. NIH iPSC-M’s behaved similarly but with more pronounced effects, including elevated CD64 and CD86 expression following LPS/IFNγ stimulation and elevated CD86, CD163, and CD206 expression following IL4 stimulation relative to unstimulated controls (**Fig. 3D**). Together, these results demonstrate that NIH iPSC-M’s polarize effectively to pro-inflammatory and reparative phenotypes in response to stimuli, with a more uniform and pronounced response compared to MDMs.

### GelMA hydrogel mechanical properties are influenced by LAP concentration

Rheological characterization demonstrated distinct photo crosslinking behavior between GelMA formulations containing 0.5% and 0.05% LAP (**Fig. 4A–B**). Formulations containing 0.5% LAP exhibited a rapid increase in storage modulus (G′) following UV initiation, whereas 0.05% LAP formulations exhibited a slower, more gradual increase in G′ during the 60-s exposure period. This difference was observed across both GelMA concentrations and degrees of modification.

**Fig 4.**
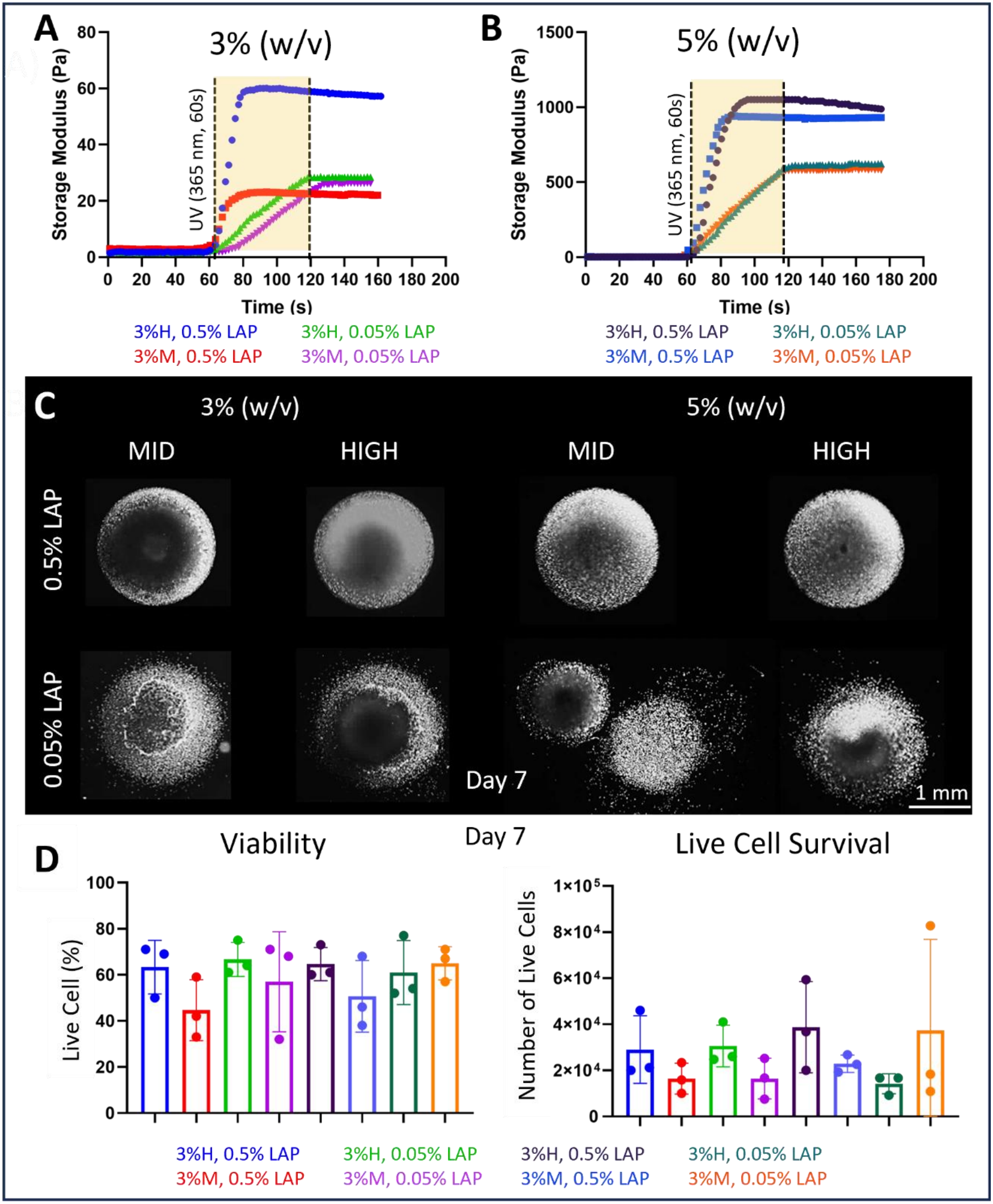
Rheological characterization and preliminary screening of macrophage-laden GelMA formulations identify LAP concentration-dependent differences in mechanical properties and stability. **A–B)** Storage modulus (G′) of Mid- and High-modification GelMA containing 0.5% or 0.05% LAP at **A)** 3% and **B)** 5% (w/v) GelMA. UV exposure occurred from 60–120 s (yellow region). **C)** Representative grayscale images (20×) of MDM-laden GelMA formulations over 7 days, demonstrating greater morphological stability of 0.5% LAP hydrogels compared with 0.05% LAP formulations. **D)** Macrophage viability and recovered live-cell number following encapsulation within selected 3% High-modification GelMA formulations compared with well-plate controls, as assessed by Trypan blue exclusion (n = 3).

Macrophage-laden GelMA hydrogels were subsequently imaged over 7 days in complete cell culture medium to assess macroscopic changes across eight formulations comprising two degrees of modification (Mid and High), two GelMA concentrations (3% and 5% w/v), and two LAP concentrations (0.5% and 0.05% w/v) (**Fig. 4C**). Hydrogels containing 0.5% LAP largely maintained their initial dimensions and circular morphology throughout the culture period. In contrast, 0.05% LAP hydrogels exhibited visible reductions in dimensions and increasingly irregular boundaries. Loss of the outer hydrogel regions was apparent within 24 h, accompanied by egress of previously encapsulated macrophages onto the underlying culture surface, while a residual hydrogel core remained visible through day 7. Differences associated with GelMA concentration or degree of modification were less readily apparent by qualitative imaging.

Macrophage viability and live-cell survival were evaluated as a preliminary screen across formulations (**Fig. 4D**). Although viability and survival varied among conditions, no significant differences were detected (n = 3). Based on viability, live-cell survival, and variability observed during this initial screen, 3% High-modification GelMA containing either 0.5% or 0.05% LAP was selected for subsequent characterization. These formulations exhibited distinct crosslinking and macroscopic behaviors, with the 0.5% LAP formulation rapidly crosslinking and largely maintaining its morphology over 7 days, whereas the 0.05% LAP formulation crosslinked more gradually and exhibited progressive loss of hydrogel dimensions with macrophage release onto the culture surface. These two formulations were selected as the two different use-cases for cell delivery vehicles (Cell Containment vs. Cell Deposition, **Fig. 1A**) and subsequently used to evaluate cell-source-dependent effects on MDM and iPSC-M viability and phenotype.

### iPSC-M’s exhibit reduced live-cell survival compared with MDMs

While percentage of viable cells remained relatively high for both iPSC-M lines after 1 day of culture (**Fig. 5A**), the number of live cells recovered was much lower than that of MDMs (**Fig. 5B**), suggesting substantial cell death prior to measurement of viability of the remaining cells at that time point. Both NIH and Selene iPSC-M’s died more than MDMs across well-plate, 0.5% LAP, and 0.05% LAP conditions. Thus, despite relatively high percent viability among the cells remaining at day 1, both iPSC-M lines exhibited markedly reduced live-cell survival relative to MDMs, independent of GelMA encapsulation.

**Fig 5.**
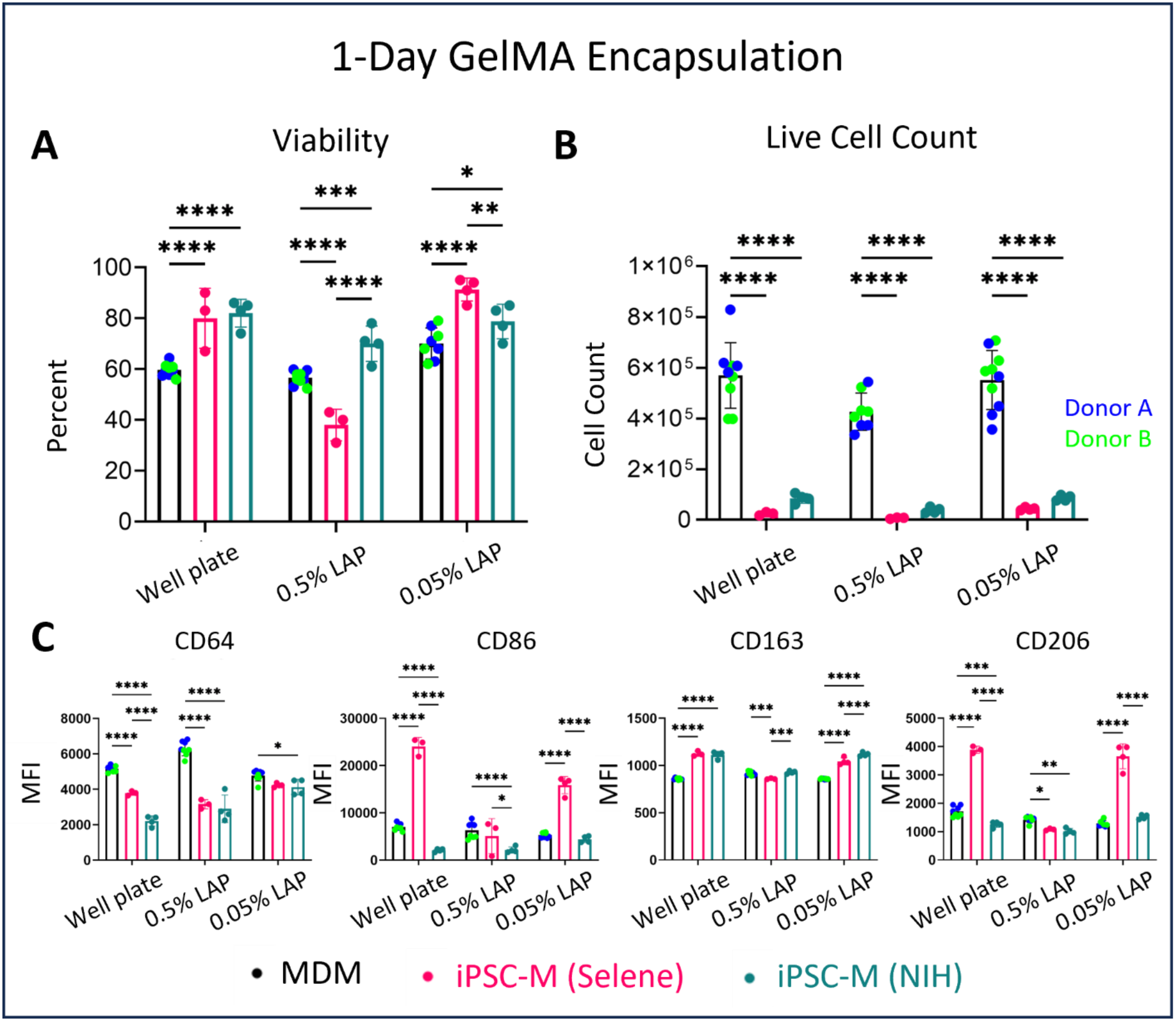
Macrophage viability, live-cell survival, and surface marker expression following 1 day of GelMA encapsulation differ by cell source and hydrogel formulation. MDMs and iPSC-M’s derived from the Selene and NIH iPSC lines were cultured in well-plate controls or encapsulated in 3% High GelMA containing either 0.5% or 0.05% (w/v) LAP for 1 day. **A)** Macrophage viability (%) and **B)** live-cell survival. **C)** Mean fluorescence intensity (MFI) of the macrophage surface markers CD64, CD86, CD163, and CD206. iPSC-M experiments consisted of Selene (n=3) and NIH (n=4) cell lines. MDM experiments included two independent biological donors, with the corresponding technical replicates (N = 2 donors, n=4-5). Data are presented as mean ± SD. Statistical significance was determined by two-way ANOVA with Tukey’s multiple comparisons test. *p < 0.05, **p < 0.01, ***p < 0.001, ****p < 0.0001.

In addition to these differences in cell viability, macrophages exhibited distinct cell-source- and formulation-dependent surface-marker profiles (**Fig. 5C**). In well-plate controls, Selene iPSC-M’s exhibited the highest CD86 and CD206 expression, whereas CD64 was highest in MDMs and CD86 was lowest in NIH iPSC-M’s. Encapsulation in GelMA hydrogels altered these profiles in a formulation-dependent manner. Within 0.5% LAP GelMA, MDMs exhibited the highest CD64 expression, CD86 expression was comparable between Selene iPSC-M’s and MDMs, and Selene iPSC-M’s exhibited lower CD163 and CD206 expression than MDMs and NIH iPSC-M’s. In contrast, within 0.05% LAP GelMA, Selene iPSC-M’s exhibited the highest CD86 and CD206 expression, and NIH iPSC-M’s exhibited the highest CD163 expression followed by Selene iPSC-M’s. The trends in CD64 expression were similar across both LAP formulations, but MDM expression of CD64 was lower and expression of CD64 by both iPSC-M lines was higher in 0.05% LAP compared to 0.5% LAP, resulting in less pronounced differences in the lower LAP formulation. Together, these findings demonstrate that iPSC-M and MDM exhibited distinct phenotypic responses that varied with both macrophage source and GelMA formulation.

### Cell source- and hydrogel formulation-dependent differences in macrophage survival and phenotype persist following 7 Days of GelMA encapsulation

After 7 days of culture, percent viability and cell survival varied considerably by cell source and GelMA formulation (**Fig. 6A**). As in the 1-day results, percent viability ranged from 40-90%, but the number of viable cells remaining was much lower for iPSC-M’s compared to MDM’s (**Fig. 6B**). In well plate controls, survival of MDMs was the highest, followed by Selene iPSC-M’s, while NIH iPSC-M survival was very low. Encapsulation within 0.5% LAP GelMA markedly reduced MDM survival to levels approaching those of the iPSC-M groups, whereas MDM survival remained high within 0.05% LAP GelMA. Together, these findings demonstrate that high endpoint viability did not necessarily correspond with greater cell survival numbers and that both macrophage source and GelMA formulation influenced cell survival after 7 days of culture.

**Fig 6.**
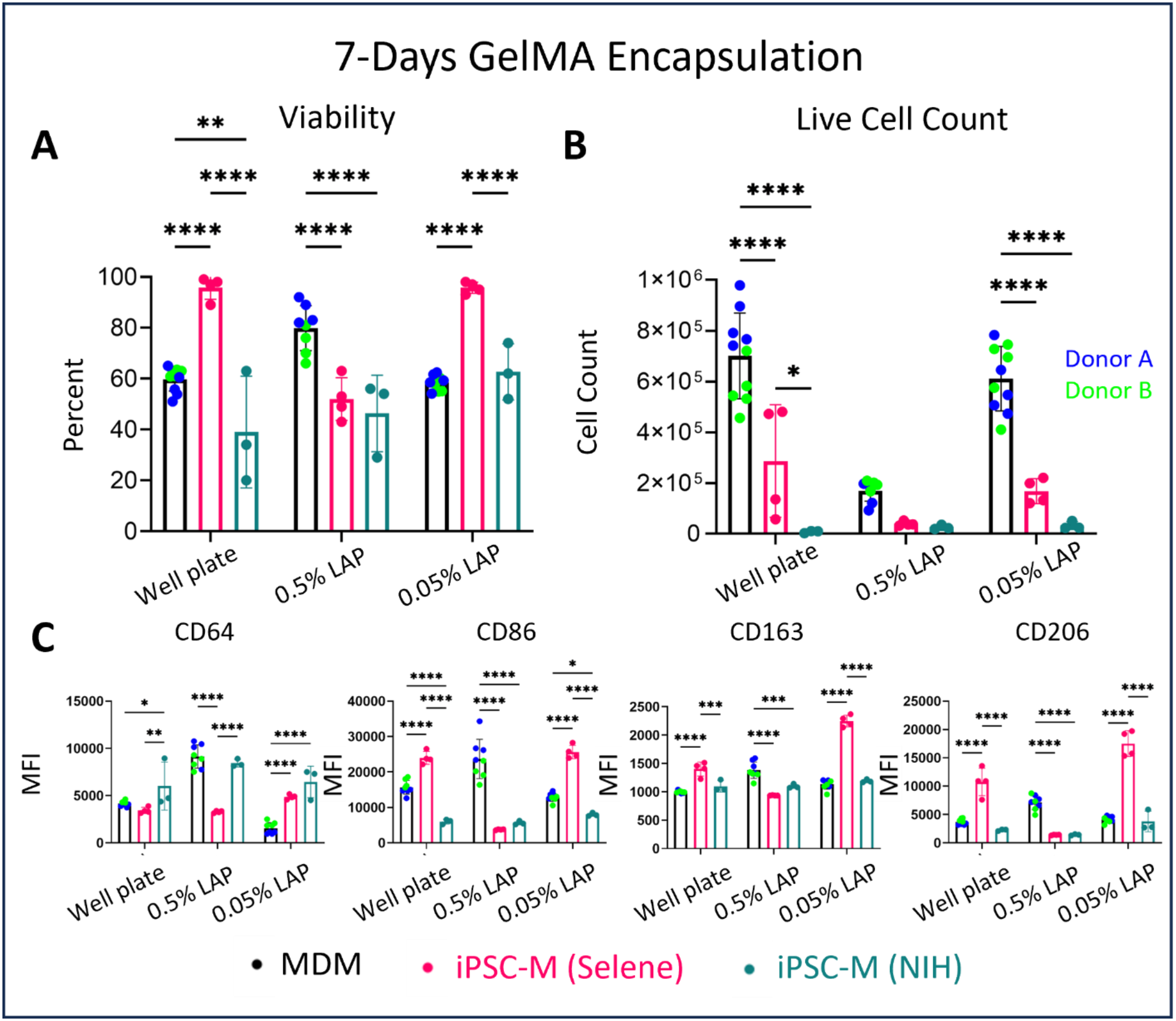
Macrophage viability, survival, and phenotype marker expression following 7 days of GelMA encapsulation differ by cell source and hydrogel formulation. MDMs and iPSC-M’s derived from the Selene and NIH iPSC lines were cultured in well-plate controls or encapsulated in 3% High GelMA containing either 0.5% or 0.05% (w/v) LAP. **A)** Macrophage viability (%) and **B)** cell survival after 7 days of encapsulation and culture across MDM, Selene iPSC-M, and NIH iPSC-M populations within each culture condition. **C)** Mean fluorescence intensity (MFI) of the macrophage surface markers CD64, CD86, CD163, and CD206 after 7 days of encapsulation and culture across the same cell sources and culture conditions. iPSC-M experiments consisted of Selene (n=4) and NIH (n=3) cell lines. MDM experiments included two independent biological donors (N = 2 donors, n=4). Data are presented as mean ± SD. Statistical significance was determined by two-way ANOVA with Tukey’s multiple comparisons test. *p < 0.05, **p < 0.01, ***p < 0.001, ****p < 0.0001.

Phenotypic differences among macrophage sources were also apparent after 7 days of culture (**Fig. 6C**). In well-plate controls, Selene iPSC-M’s exhibited higher CD86, CD163, and CD206 expression than MDMs and NIH iPSC-M’s, whereas NIH iPSC-M’s exhibited the highest CD64 expression. GelMA encapsulation altered these relative profiles in a formulation-dependent manner. Within 0.5% LAP GelMA, MDMs exhibited higher CD86, CD163, and CD206 expression than both iPSC-M lines, while NIH iPSC-M’s exhibited CD64 expression comparable to that in MDMs and greater than in Selene iPSC-M’s. In contrast, within 0.05% LAP GelMA, Selene iPSC-M’s maintained higher CD86, CD163, and CD206 expression than MDMs and NIH iPSC-M’s, while both iPSC-M lines exhibited higher CD64 expression than MDMs. Thus, after 7 days, the relative phenotype of each macrophage source remained dependent on the GelMA environment, with the most pronounced differences between formulations observed in Selene iPSC-M’s.

### Soluble Factors from GelMA-Encapsulated iPSC-M’s Alter MDM Surface Marker Expression

Finally, we designed a preliminary experiment to evaluate whether GelMA-encapsulated Selene iPSC-M’s influence surrounding macrophages through soluble signaling, since immunomodulation is an important goal of macrophage cell therapies. Selene iPSC-M’s were encapsulated within 3% high-modification GelMA formed with 0.05% LAP, and co-cultured with MDMs using a transwell system (**Fig. 7A**). Experimental groups were staggered such that MDMs co-cultured with encapsulated iPSC-M’s for 1 or 7 days were harvested and analyzed on the same experimental day. After 1 day of co-culture, MDM expression of CD64, CD163, and CD206 remained comparable to MDM-only controls, while CD86 expression was decreased (**Fig. 7B**). After 7 days of co-culture, MDMs exhibited increased CD206 expression and decreased CD163 expression compared with MDM-only controls, while CD64 and CD86 expression remained unchanged (**Fig. 7C**).

**Fig 7.**
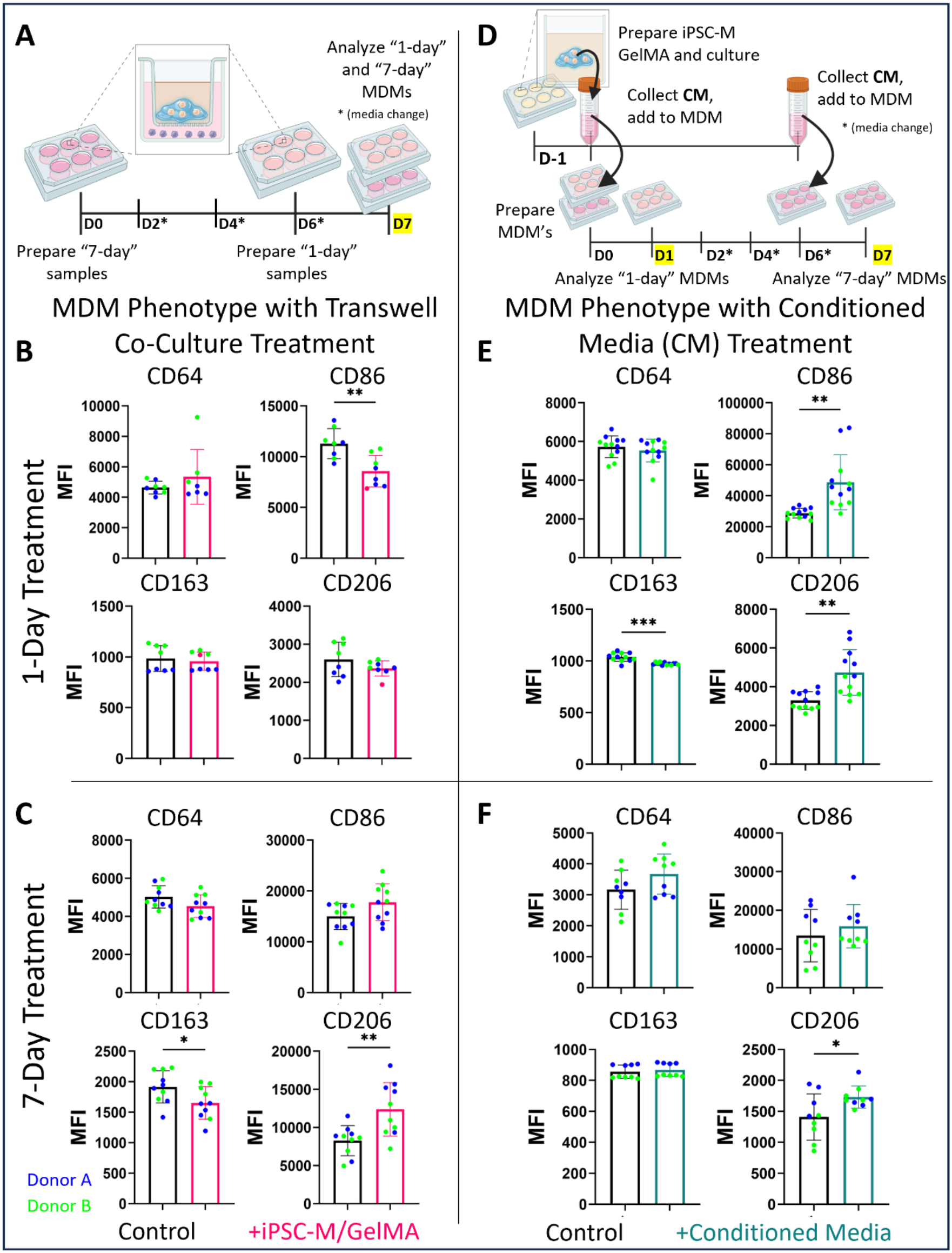
Soluble factors from GelMA-encapsulated iPSC-M’s alter MDM surface marker expression. **A)** Selene iPSC-M’s encapsulated in 3% high-modification GelMA with 0.05% (w/v) LAP were co-cultured with MDMs for 1 or 7 days using staggered experimental setups to enable simultaneous analysis. **B–C)** MDM expression of CD64, CD86, CD163, and CD206 following **(B)** 1 or **(C)** 7 days of transwell co-culture compared with MDM-only controls. **D)** Conditioned media collected after 1 or 7 days of iPSC-M culture within GelMA was applied to MDMs for 24 h. **E–F)** MDM surface marker expression following 24-h exposure to conditioned medium collected after **(E)** 1 or **(F)** 7 days of iPSC-M culture compared with untreated controls. Transwell experiments included two MDM donors with four replicates per donor and condition (N = 2, n = 4/donor); conditioned-media experiments included two MDM donors with five replicates per donor and condition (N = 2, n = 5/donor). Data are presented as mean ± SD. Two-tailed t-test. *p < 0.05, **p < 0.01, ***p < 0.001, ****p < 0.0001.

A complementary conditioned-media experiment was performed to determine whether soluble factors released from GelMA-encapsulated iPSC-M’s were sufficient to alter MDM surface-marker expression (**Fig. 7D**). Conditioned media was collected from iPSC-M’s after either 1 or 7 days of culture within 0.05% LAP GelMA and subsequently applied to separately prepared MDM cultures for 24 h. MDMs exposed to conditioned media collected after 1 day of iPSC-M culture exhibited increased CD86 and CD206 expression and decreased CD163 expression compared with untreated controls, while CD64 expression remained unchanged (**Fig. 7E**). MDMs exposed to conditioned media collected after 7 days of iPSC-M culture exhibited increased CD206 expression, while CD64, CD86, and CD163 remained comparable to untreated controls (**Fig. 7F**). Together, these results demonstrate that soluble factors released by GelMA-encapsulated iPSC-M’s alter MDM surface-marker expression, with the magnitude and marker profile of the response differing between transwell co-culture and conditioned-medium treatment.

## Discussion

This study demonstrates that macrophage responses to a biomaterial delivery platform depend on macrophage source, iPSC line, and biomaterial formulation, and that encapsulated iPSC-M’s can influence surrounding macrophages through soluble signaling. Our findings demonstrate that iPSC source influences both baseline macrophage phenotype and the response to GelMA encapsulation, such that responses observed in primary MDMs were not consistently predictive of those observed in iPSC-M’s. GelMA formulation also strongly influenced the phenotype of encapsulated iPSC-M’s.

Furthermore, the GelMA-encapsulated iPSC-M system was associated with phenotypic changes in surrounding MDMs through soluble signaling, suggesting that biomaterial-delivered iPSC-M’s may influence both the transplanted cell population and the surrounding immune environment.

A major finding was that macrophage phenotype and biomaterial response depended on cell source. Selene and NIH iPSC-M’s exhibited distinct baseline surface-marker profiles, and both differed from primary MDMs. Previous studies have similarly identified transcriptional and functional differences between iPSC-M’s and primary blood-derived macrophages, as well as variability among macrophages generated from different iPSC sources (reviewed in Ref [26], [27–29]). Our polarization experiments further demonstrated cell-source-dependent responses to identical biochemical stimuli. Notably,

IL-4 stimulation increased CD86 expression in both iPSC-M’s and MDMs alongside the expected increase in CD206. Although CD86 is commonly associated with pro-inflammatory macrophage activation, increased CD86 following IL-4 stimulation has also been reported in iPSC-derived macrophages by Schinke et al. and in primary human monocyte/macrophage systems [30]. These findings emphasize that individual surface markers should not be interpreted independently as evidence of discrete macrophage phenotypes.

These source-dependent differences became particularly apparent following GelMA hydrogel encapsulation. Selene iPSC-M’s exhibited greater formulation-dependent changes in surface-marker expression than NIH iPSC-M’s, identifying Selene as the more phenotypically responsive of the two iPSC-M lines under the conditions evaluated.

Importantly, these differences emerged rapidly: after only 1 day, Selene iPSC-M’s within 0.05% LAP GelMA exhibited elevated CD86 and CD206, but not when encapsulated within 0.5% LAP GelMA. After 7 days, this formulation-dependent divergence became broader, with Selene iPSC-M’s exhibiting higher CD86, CD163, and CD206 in 0.05% LAP than the other cell sources, whereas these markers were comparatively reduced in 0.5% LAP. The concurrent expression of CD86 with CD163 and CD206 shares features with the IL-4-stimulated phenotype observed in our polarization experiments and further argues against interpretation using a binary inflammatory/reparative framework. In contrast, NIH iPSC-M’s exhibited comparatively modest formulation-dependent changes. Together, these findings suggest that sensitivity to biomaterial-derived cues can depend on the originating iPSC line and that these differences can emerge within 24 h and persist or evolve during prolonged culture. Such cell-product-specific responses may become increasingly important as iPSC platforms are engineered to generate macrophages with application-specific functions.

Shibata et al., for example, recently demonstrated that genetic modification of iPSCs prior to differentiation produced macrophages with altered inflammatory signaling, cytokine production, and transcriptional profiles that enhanced therapeutic activity across multiple solid tumor models [31]. These findings highlight the functional diversity that can be engineered into iPSC-M products and reinforce the need to evaluate biomaterial delivery platforms in the context of the specific therapeutic cell product being delivered.

GelMA formulation also produced distinctly different physical and biological environments. The 0.5% LAP formulations largely maintained their macroscopic structure, whereas the 0.05% LAP formulation progressively lost its initial dimensions, resulting in release and deposition of macrophages onto the underlying culture surface. These properties represent two potentially distinct modes of macrophage delivery: a more stable hydrogel capable of maintaining cell containment and a less stable formulation that initially encapsulates cells but subsequently permits their release. Live-cell survival further demonstrated that the biological consequences of these environments depended on cell source. Both iPSC-M lines exhibited substantially lower survival than MDMs at day 1, including under well-plate conditions, indicating an underlying cell-source-dependent difference that was not specific to GelMA. By day 7, however, 0.5% LAP GelMA also substantially reduced MDM survival, eliminating much of the survival advantage observed in well-plate and 0.05% LAP conditions. Thus, biomaterial selection should consider not only whether a delivery system is intended to contain or release therapeutic cells, but also how its properties interact with the specific macrophage source to influence viable-cell survival and phenotype over time.

Effective macrophage cell therapies may also need to modulate the phenotype of host macrophages at the target site, which has been previously demonstrated for pro-inflammatory CAR macrophages and reparative macrophages overexpressing IL-4 [32, 33]. We therefore investigated whether the GelMA-encapsulated iPSC-M system could influence surrounding macrophages through soluble signaling. Prolonged transwell co-culture increased MDM CD206 and decreased CD163 expression, while conditioned media produced additional marker-specific changes. These experiments provide initial proof-of-concept that soluble signals generated within the iPSC-M–GelMA system can influence surrounding macrophage phenotype. However, because a cell-free GelMA control was not included, these effects cannot be attributed exclusively to iPSC-M-secreted factors, particularly given the progressive loss of the 0.05% LAP hydrogel during culture. The low survival of iPSC-M’s at later timepoints further complicates attribution to active secretion by viable cells. Future studies incorporating cell-free GelMA, non-encapsulated iPSC-M, and matched conditioned-media controls will be required to distinguish macrophage-derived, material-derived, and cell–material-interaction-dependent effects.

Several additional limitations should be considered. Sequential iPSC-M production confounded harvest number with encapsulation duration, preventing differences between the 1- and 7-day groups from being attributed solely to duration of encapsulation within GelMA. Finally, the use of FBS in the culture media introduces xenogeneic and incompletely defined components that may influence macrophage survival and phenotype and limit clinical translation. Future studies incorporating synchronized iPSC-M production, longitudinal material characterization, and defined serum-free or xeno-free conditions will be important for validating these findings in a translational context.

Overall, these findings demonstrate that iPSC-derived macrophages cannot be treated as a uniform substitute for primary MDMs when designing biomaterial-assisted macrophage therapies. Rather, macrophage source and biomaterial formulation represent interacting design variables that influence both viable-cell survival and phenotype over time. Selene and NIH iPSC-M’s differed not only from MDMs but also from one another in their responses to the same GelMA environments, while the iPSC-M–GelMA system retained the capacity to influence surrounding macrophages through soluble signaling.

These findings suggest that biomaterial delivery platforms developed using primary macrophages may require cell-source- and potentially iPSC-line-specific optimization before translation to iPSC-derived macrophage therapies.

## Conclusion

To our knowledge, this study is the first to directly compare the responses of human MDMs and multiple iPSC-M lines to biomaterial encapsulation across different biomaterial formulations and durations of culture. We identified substantial differences between MDMs and iPSC-M’s, as well as between iPSC-M lines, in baseline phenotype, cell survival, and responses to GelMA encapsulation. Importantly, biomaterial formulation did not produce a uniform response across macrophage sources, demonstrating that cell source and material properties interact to determine macrophage behavior over time following encapsulation. The GelMA-encapsulated iPSC-M system was also capable of altering the phenotype of surrounding macrophages through soluble signaling, suggesting that its influence may extend beyond the delivered cell population, although the relative contributions of the cells and material require further investigation. Together, these findings establish macrophage source and biomaterial properties as important and interconnected considerations for macrophage cell delivery and suggest that biomaterial formulations may need to be tailored to the specific therapeutic cell product and intended delivery strategy. As iPSC-M’s advance toward translational applications, understanding these cell-material interactions will be important for designing delivery systems that support viable-cell survival and the desired therapeutic phenotype and function.

## Declaration of Generative AI and AI-Assisted Technologies in the Writing Process

During the preparation of this work Drexel ChatGPT Edu was used to review grammar and sentence structure. After using this tool/service, the authors reviewed and edited the content as needed and take full responsibility for the content of the published article.

## Data Availability

All data available upon request from the corresponding authors.

## Funding Sources and acknowledgements

The author(s) declare financial support was received for this article. SS was supported by the Fulbright U.S. Student Program, which is sponsored by the Institute of International Education (IIE) and the German-American Fulbright Commission, and by the Banu Onaral Global Innovation Fellowship, which is sponsored by Drexel University. This study was made possible by the German Center of Lung Research (DZL) to NL. This project has received funding from the European Research Council (ERC) under the European Union’s Horizon 2020 research and innovation program (grant agreement No. 852178) (grant agreement No. 101100859 “iPYRO” and No. 101158172 “iMAClung). The work is also funded by the Deutsche Forschungsgemeinschaft (DFG, German Research Foundation) under Germany’s Excellence Strategy -EXC 2155 -project number 390874280 and REBIRTH Research Center for Translational Regenerative Medicine “Förderung aus Mitteln des Niedersächsischen Vorab” (grant: ZN3340). The work is also funded by the Deutsche Forschungsgemeinschaft (DFG, German Research Foundation) LA 3680/8-1 and LA 3680/9-1. NL was also funded by zukunft.niedersachsen (Federal State of Lower Saxony), R2N.Micro-Replace-Systems. The work received also funding from the “zukunft.niedersachsen” program of the Lower Saxony Ministry of Research, project number N001319 (ZN4689). The work also received funding by the SPARK BIH (01BIHTP2521B) funding scheme within the National Strategy for Gene- and Cell-based Therapies. Additional funding was provided by the German Center of Lung Research (DZL) and the Federal Ministry of Research, Technology and Space (BMFTR, SMARTibone project) (N.L.). This work was supported by the Fraunhofer Internal Programs under Grant No.

Attract 40-01696.

## CRediT Authorship Contribution Statement

**Samuel Sung:** Writing-review & edit, Writing-original draft, Visualization, Validation, Project administration, Methodology, Investigation, Formal Analysis, Data curation, Conceptualization. **Carina Zirkler:** Writing-review & edit, Writing-original draft, Visualization, Validation, Project administration, Methodology, Investigation, Formal Analysis, Data curation, Conceptualization. **Felicity Eggers:** Methodology, Investigation, Data curation. **Emilio Valdivia:** Methodology, Investigation, Data curation. **Nico Lachmann:** Visualization, Supervision, Resources, Project administration, Data curation, Methodology, Investigation, Funding acquisition, Conceptualization. **Kara L. Spiller:** Writing-review & edit, Writing-original draft, Visualization, Supervision, Resources, Project administration, Data curation, Methodology, Investigation, Funding acquisition, Conceptualization.

## Correspondence

Requests for materials should be addressed to Kara L. Spiller and Nico Lachmann.

