## Supplemental Information and Figures for "Effects of Hydrogel Properties on Human iPSC-Derived Macrophage Phenotype"

[*]Co-corresponding authors

### Supp. Table 1 | Media formulations used for feeder-free specification and differentiation of human iPSCs into iPSC-derived macrophages

| **Description** | | **Supplier** | **Cat. Number** | **Final Concentration** |
| --- | --- | --- | --- | --- |
| **Essential 6 media** | DMEM/F-12 | Gibco | #11320033 | |
| | Ascorbic Acid 2-phosphate | Sigma-Aldrich | #A8960 | Ascorbic Acid 2-Phosphate (64 mg/L) |
| | Sodium Selenite | Sigma-Aldrich | #S5261 | Sodium Selenite (14 µg/L) |
| | NaHCO3 | Sigma-Aldrich | #S6014 | NaHCO3 (543 mg/L) |
| | Insulin | Sigma-Aldrich | #I9278 | Insulin (20 mg/L) |
| | Human Recombinant Transferrin | Sigma-Aldrich | #T0665 | Human Recombinant Transferrin (10.7 mg/L) |
| **Essential 8 media** | DMEM/F-12 | Gibco | #11320033 | |
| | Ascorbic Acid 2-phosphate | Sigma-Aldrich | #A8960 | Ascorbic Acid 2-Phosphate (64 mg/L) |
| | Sodium Selenite | Sigma-Aldrich | #S5261 | Sodium Selenite (14 µg/L) |
| | NaHCO3 | Sigma-Aldrich | #S6014 | NaHCO3 (543 mg/L) |
| | Insulin | Sigma-Aldrich | #I9278 | Insulin (20 mg/L) |
| | Human Recombinant Transferrin | Sigma-Aldrich | #T0665 | Human Recombinant Transferrin (10.7 mg/L) |
| | TGFβ | | | TGFβ (2ng/mL) |
| | bFGF | | | bFGF (100ng/mL) |
| **Mesoderm Priming Ia** | **Essential 8 medium** | In house | | |
| | hVEGF | Peprotech | #AF-100-20A | hVEGF (50ng/ml) |
| | hBMP4 | Peprotech | #120-05ET | hBMP4 (50ng/ml) |
| | hSCF | Peprotech | #300-07 | hSCF (20ng/ml) |
| | Y27632 | Tocris | #1254/50 | 10 µM |
| **Mesoderm Priming Ib** | **Essential 6 medium** | In house | | |
| | hVEGF | Peprotech | #AF-100-20A | hVEGF (50ng/ml) |
| | hBMP4 | Peprotech | #120-05ET | hBMP4 (50ng/ml) |
| | hSCF | Peprotech | #300-07 | hSCF (20ng/ml) |
| | Y27632 | Tocris | #1254/50 | 10 µM |
| **Mesoderm priming II** | **Essential 6 medium** | In house | | |
| | hVEGF | Peprotech | #AF-100-20A | hVEGF (50ng/ml) |
| | hBMP4 | Peprotech | #120-05ET | hBMP4 (50ng/ml) |
| | hSCF | Peprotech | #300-07 | hSCF (20ng/ml) |
| | hIL3 | Peprotech | #200-03 | hIL3 (25ng/ml) |
| **Differentiation I** | X-Vivo 15 | LONZA | | |
| | hIL3 | Peprotech | #200-03 | hIL3 (25ng/ml) |
| | hMCSF | Peprotech | | hMCSF (50ng/ml) |
| **Differentiation II** | RPMI 1640 | | | |
| | Heat-inactivated FBS | | | |
| | Pen-Strep | | | |
| | hMCSF | Peprotech | | hMCSF (50ng/ml) |
| **6-well suspension plate** | | GreinerBio | #657185 | |

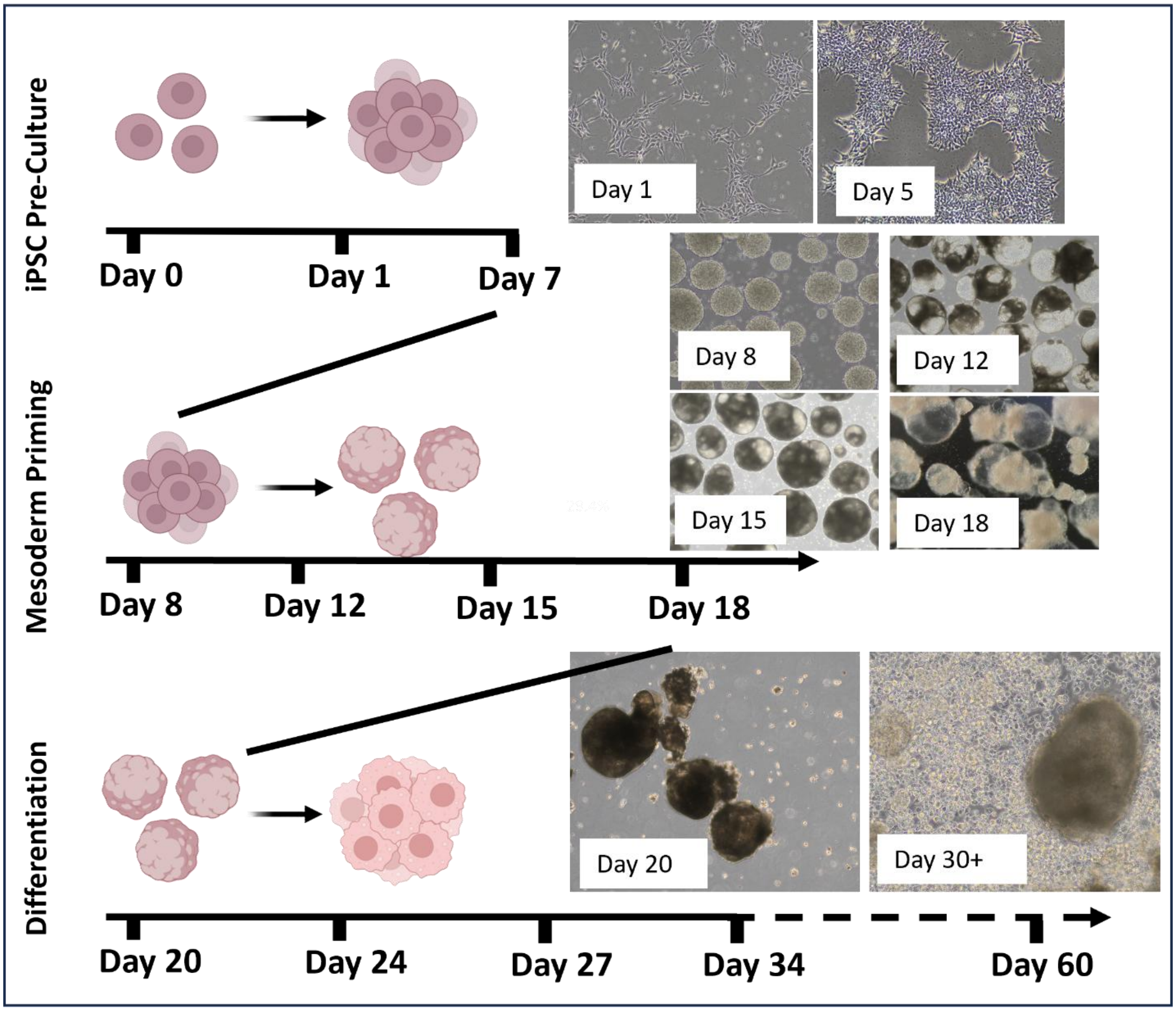



**Supp. Fig. 1 | Schematic overview of iPSC-derived macrophage production.** Human induced pluripotent stem cells (iPSCs) were expanded under feeder-free conditions before transfer to suspension culture to initiate mesoderm priming. Cells sequentially progressed through Mesoderm Priming Ia, Ib, and II conditions, promoting mesodermal and hematopoietic specification and the formation of three-dimensional hematopoietic organoids (“hemanoids”). Following hemanoid formation, cultures were transitioned to myeloid differentiation conditions containing IL-3 and M-CSF, supporting further hematopoietic specification and establishment of continuously producing cultures. Mature hemanoids subsequently released mononuclear myeloid cells into suspension, which were collected during sequential harvests while the hemanoids were retained for continued cell production. Harvested cells were subsequently terminally differentiated with M-CSF to generate iPSC-derived macrophages (iPSC-Ms) for downstream experiments.

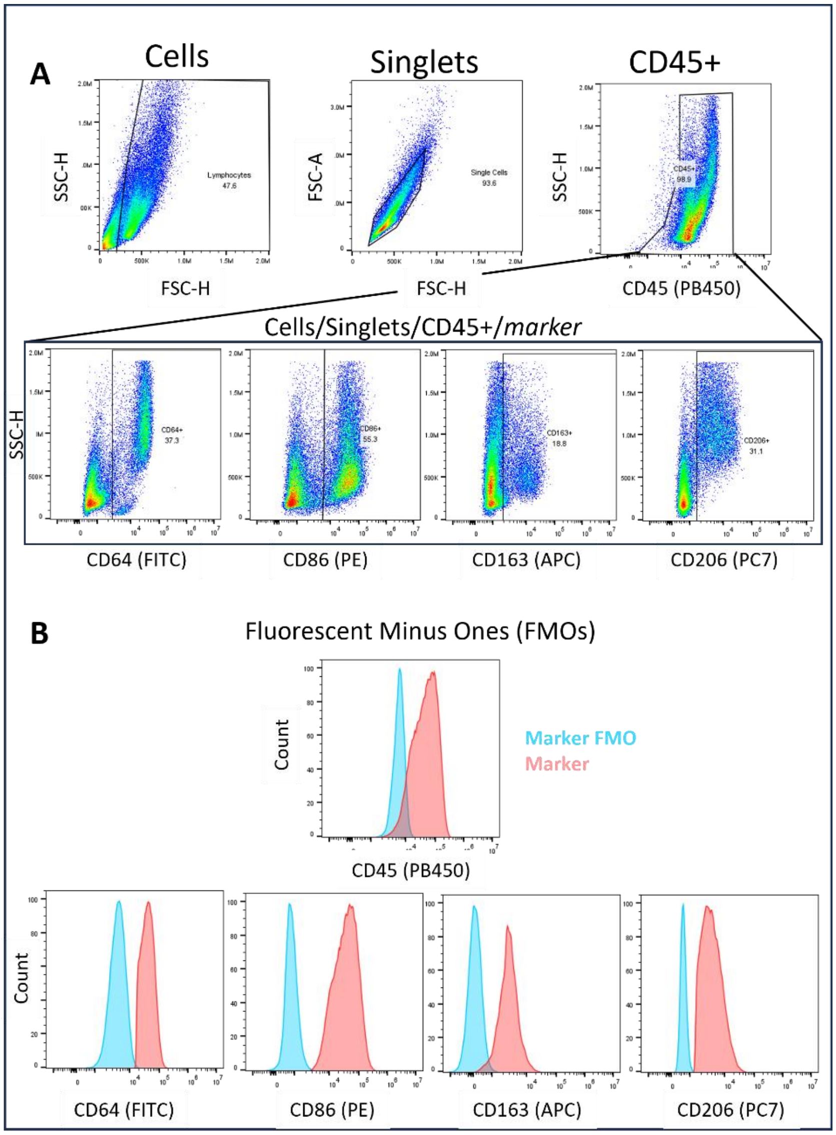


**Supp. Fig. 2 | Flow cytometry gating strategy and fluorescence-minus-one controls for macrophage phenotype analysis. A)** Representative sequential gating strategy used for flow cytometric analysis. Cells were identified from all acquired events based on SSC-H versus FSC-H, followed by singlet discrimination using FSC-A versus FSC-H. CD45+ cells were identified using SSC-H versus CD45 (PB450), and the CD45+ population was subsequently analyzed for expression of CD64, CD86, CD163, and CD206 using individual SSC-H versus marker-fluorescence gates. **B)** Representative fluorescence histograms for CD64, CD86, CD163, and CD206 showing the corresponding fluorescence-minus-one (FMO) control overlaid with the fully stained sample. FMO controls were used to establish marker-positive gating boundaries while accounting for fluorescence spread from the remaining fluorophores in the staining panel.

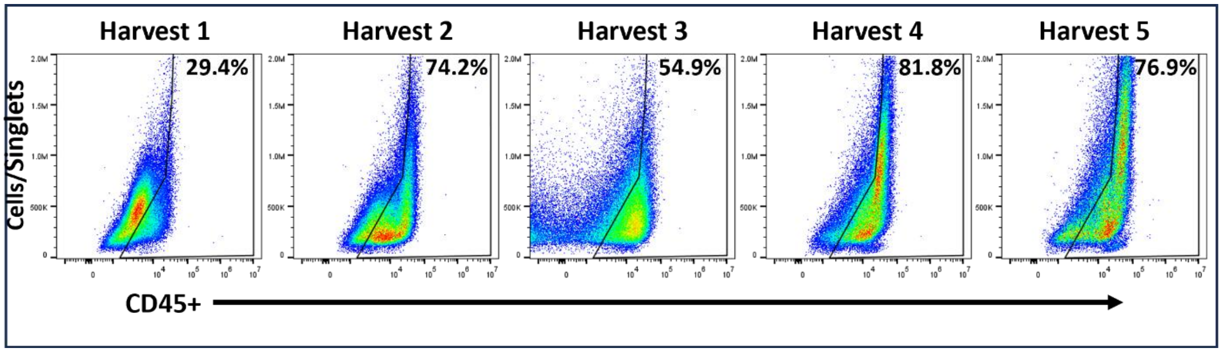


Supp. Fig. 3 | CD45 expression across sequential mononuclear cell harvests from iPSC-derived organoids. Percentage of CD45+ cells within the single-cell population was assessed by flow cytometry across five sequential harvests from iPSC-derived organoid cultures. CD45 positivity increased from approximately 30% at Harvest 1 to 74% at Harvest 2, followed by 55% at Harvest 3, 81% at Harvest 4, and 76% at Harvest 5. Harvests demonstrate increased representation of CD45+ hematopoietic cells following the initial harvest, with variability across subsequent collections.
